# P2Y14 Restrains Glucose-Stimulated Insulin Secretion and Remodels the Microtubule Network in Mouse Pancreatic β-Cells

**DOI:** 10.64898/2026.11.30.770049

**Authors:** Lucy Artemis Xu, Mohammad Ovais Azizzanjani, Rachel E. Turn, Peter K. Jackson

## Abstract

Glucose-stimulated insulin secretion (GSIS) in pancreatic β-cells is tuned by G protein-coupled receptors (GPCRs). Several stimulatory receptors are well-studied, but the mechanisms by which inhibitory receptors, such as the UDP-glucose receptor P2Y14, suppress insulin secretion are less well understood. It is also unclear how an inhibitory input modifies the response to stimulatory ones. Using MIN6-6 pancreatic β-cells and Nano-Glo luciferase assays, we demonstrated that P2Y14 stimulation inhibited insulin secretion only under high glucose (HG) conditions, including when secretion was driven by agonists for stimulatory GPCRs FFAR4 and GLP1R. Using immunofluorescence, we showed that P2Y14 stimulation antagonized the FFAR4 insulin secretion pathway, returning TUG891-induced ciliary elongation to the high-glucose baseline. Furthermore, while microtubule assembly and disassembly dynamics remain relatively unaltered compared to high glucose conditions, we observe that UDP-glucose (UDP-G) treatment leads to delayed microtubule deacetylation compared to HG alone. P2Y14 stimulation also led to altered membrane dynamics, leading to the early formation of phospho-PKA-substrate and SNAP25-positive nodules and later streaks near the cell surface that were not seen under HG condition. Within these streaks, phospho-PKA substrates and SNAP25 colocalize with microtubules while insulin lies adjacent to the streaks. Phosphoproteomic analysis provides further support for the differential regulation of cellular machinery between HG and HG + UDP-glucose treatment. These results are consistent with P2Y14 acting as a glucose-gated brake that engages the microtubule and exocytotic machinery.

## INTRODUCTION

Glucose-stimulated insulin secretion (GSIS) is the primary mechanism employed by pancreatic islets to regulate blood glucose and is disrupted in diabetes.^1^ Glucose initiates insulin secretion, but it does not alone determine how much insulin is released. In pancreatic β-cells, glucose metabolism raises the ATP/ADP ratio, closing ATP-sensitive potassium channels and depolarizing the membrane. Calcium then enters through voltage-gated channels and triggers fusion of docked insulin granules. Glucose metabolism also amplifies secretion by sensitizing exocytotic machinery to calcium, while different insulin-modulating G protein-coupled receptors (GPCRs) fine-tune this response, acting either amplifiers or suppressors of insulin secretion. Stimulatory inputs include circulating incretins (GLP-1 and GIP) from the gut,^2–6^ lipids acting on free fatty acid receptors including FFAR1 and FFAR4,^7–10^ and locally released α-cell proglucagon peptides acting on GLP1R and GCGR.^9, 11^ Inhibitory Gi/o-coupled inputs include somatostatin from δ-cells, dopamine from β- and α-cells, and adrenaline acting on α2A-adrenergic receptors. Other negative regulators include prostaglandin E2 receptor EP3 and, less studied, P2Y14.^12^

Among inhibitory β-cell GPCRs, P2Y14 is a useful case for asking how an inhibitory signal depends on glucose. It belongs to the P2Y family of nucleotide receptors. Extracellular nucleotides signal through P2X ligand-gated ion channels, which respond within milliseconds,^13^ or through P2Y GPCRs, whose responses are slower and can persist longer through second-messenger signaling.^14^ In MIN6 cells, a mouse β-cell line, agonists of the P2Y1 and P2Y6 receptors increase insulin secretion.^15^ P2Y14 stands apart in how it signals and what it senses. Unlike P2Y1 and P2Y6 (which couple to Gαq), it couples to Gi/o proteins which lower cAMP. Unlike the Gi/o-coupled ADP receptors P2Y12 and P2Y13, it responds mainly to UDP-sugars, of which UDP-glucose (UDP-G) is the best studied.^16^

UDP-G is a plausible endogenous ligand in β-cells. It is made during glucose metabolism and is a substrate for glycosylation reactions.^17^ Once modified, it is released through the secretory pathway.^18^ P2Y14 is detected at the surface of human and mouse β-cells.^17^ When expressed in MIN6 cells, it localizes to the primary cilium, a microtubule-based sensory structure.^9^ In human islets and in INS-1 cells, a rat β-cell line, UDP-G inhibits GSIS, and in INS-1 cells it also lowers cAMP. The effect is lost when P2Y14 is knocked down in INS-1 cells. Furthermore, it is blocked in human islets by pertussis toxin, which inactivates Gi/o signaling.^19^

In β-cells, microtubules serve both as tracks to deliver insulin from the Golgi to the plasma membrane and as a “cage” at the cell periphery to prevent spurious release.^20, 21^ Glucose destabilizes this peripheral meshwork, causing peripheral microtubule depolymerization and deacetylation that enables insulin granule release.^11, 20, 21^ Stimulatory signaling also acts on microtubule formation: Golgi-derived microtubule nucleation is controlled by cAMP and EPAC2, both of which are effectors engaged by GLP1R.^11^ Stimulatory GPCRs also modulate microtubule functionality in a receptor-specific manner. For example, TUG891 activation of FFAR4 leads to elongation of the primary cilium. Furthermore, both TUG891 and Exendin-4 (Ex4), a GLP1R agonist, lead to localized suppression of microtubule deacetylation.^11^ In contrast, how an inhibitory receptor acts on the microtubule cytoskeleton is unknown. β-cells also receive stimulatory and inhibitory inputs at the same time, yet most studies test one receptor at a time. How an inhibitory input modifies the response to stimulatory ones, and whether it does so only when glucose is high, is therefore unclear.

We addressed these questions with P2Y14 in MIN6 cells. We paired the P2Y14 agonist UDP-G with agonists of two stimulatory GPCRs, FFAR4 and GLP1R. We had previously defined how each remodels the microtubule network in these cells.^11^ Both FFAR4 and P2Y14 signal from the primary cilium, whereas GLP1R is not consistently ciliary.^9, 11^ To assess how P2Y14 suppresses insulin secretion, we compared how UDP-G alters the insulin secretion response with and without high glucose and with and without co-stimulation with FFAR4 and GLP1R agonists. We used a combination of insulin secretion assays, imaging, and mass spectrometry approaches to establish a baseline for understanding how inhibitory versus activating signals work in concert to regulate insulin secretion in pancreatic β-cells.

## RESULTS

### Model Systems

We used two established mouse pancreatic β-cell lines, MIN6 and MIN6-6, to investigate how UDP-G-mediated P2Y14 activation influences GSIS with and without co-stimulation of FFAR4 and GLP1R. All experiments were performed after at least 48hr of serum starvation at 5 mM glucose and in serum-free medium. This minimizes potential confounding factors such as nucleotides, metabolites, hormones, lipids, and other serum-derived factors that may also influence insulin secretion. Additionally, cells were pre-incubated under low-glucose (LG) conditions (2.8 mM) for 2hr, after which the medium was replaced with fresh LG medium to minimize the influence of factors secreted by the cells during the pre-incubation period.

MIN6-6 is an engineered MIN6 subclone expressing a NanoLuc reporter that is co-secreted with insulin and has been validated for luminescence-based assessment of insulin secretion.^22^ We used MIN6-6 cells for functional measurements of insulin secretion, whereas parental MIN6 cells were used for imaging and mass spectrometry analyses to preserve an endogenous signaling context.

\ 5 5 insulin secretion response mirroring that seen *in vivo*, relative ease of propagation, and their clonal, relatively homogeneous cell populations. Yet, both MIN6 and MIN6-6 have important limitations. First, immortalized β-cell lines only partially recapitulate the physiological signaling environment and functional complexity of primary pancreatic β-cells. Second, because these are mouse cell lines, the biological mechanisms identified here may not completely recapitulate what is observed in humans. Third, genetic manipulation, including transient transfection, stable gene knockout, and site-directed mutagenesis, can be technically challenging and may introduce off-target effects (*e.g*., spurious defects in insulin secretion), potentially complicating detailed mechanistic investigations. To address these limitations, we employed complementary imaging and mass spectrometry approaches across multiple experimental conditions, enabling us to investigate how P2Y14 stimulation modulates FFAR4- and GLP1R-coordinated GSIS in MIN6 cells. Together, these cells provide a clean model system to dissect cellular mechanisms and phenotypes.

### UDP-G lowers secretion only in the presence of high glucose

Under physiological conditions, β-cells simultaneously receive stimulatory and inhibitory GPCR inputs, yet most studies have only examined the mechanisms and functions of these receptors in isolation. To determine how crosstalk between inhibitory and stimulatory receptors may alter the insulin secretion response, we compared secretion levels in MIN6-6 cells between UDP-G alone and UDP-G in combination with agonists of two stimulatory receptors, FFAR4 (TUG891) and GLP1R (Ex4). Each agonist raised secretion above the glucose response, and together they raised it more than either one alone.^9^ The combination therefore gives the largest stimulated secretion against which to test whether P2Y14 suppresses GPCR-induced insulin secretion. We ran the conditions in low and high glucose to test whether UDP-G acts only when glucose is high.

We used the following standard experimental design and stimulus/drug concentrations throughout the experiments described below. MIN6-6 cells were serum-starved for 48 hr and equilibrated under low glucose (LG; 2.8 mM) for 2hr before the start of the experiments. Cells were then stimulated under conditions combining LG or high glucose (HG; 16.7 mM) with TUG891 (FFAR4 agonist, 50 µM), Exendin-4 (GLP1R agonist, 20 nM), and UDP-G (P2Y14 agonist, 100 µM). These concentrations were chosen as they maximized the insulin secretion response while minimizing apparent off-target effects, based on our previous optimization. The ratio of secreted to intracellular insulin was measured 15 min after stimulation as previously described, with modifications^11^ (**Fig. 1A**).

**Fig. 1.**
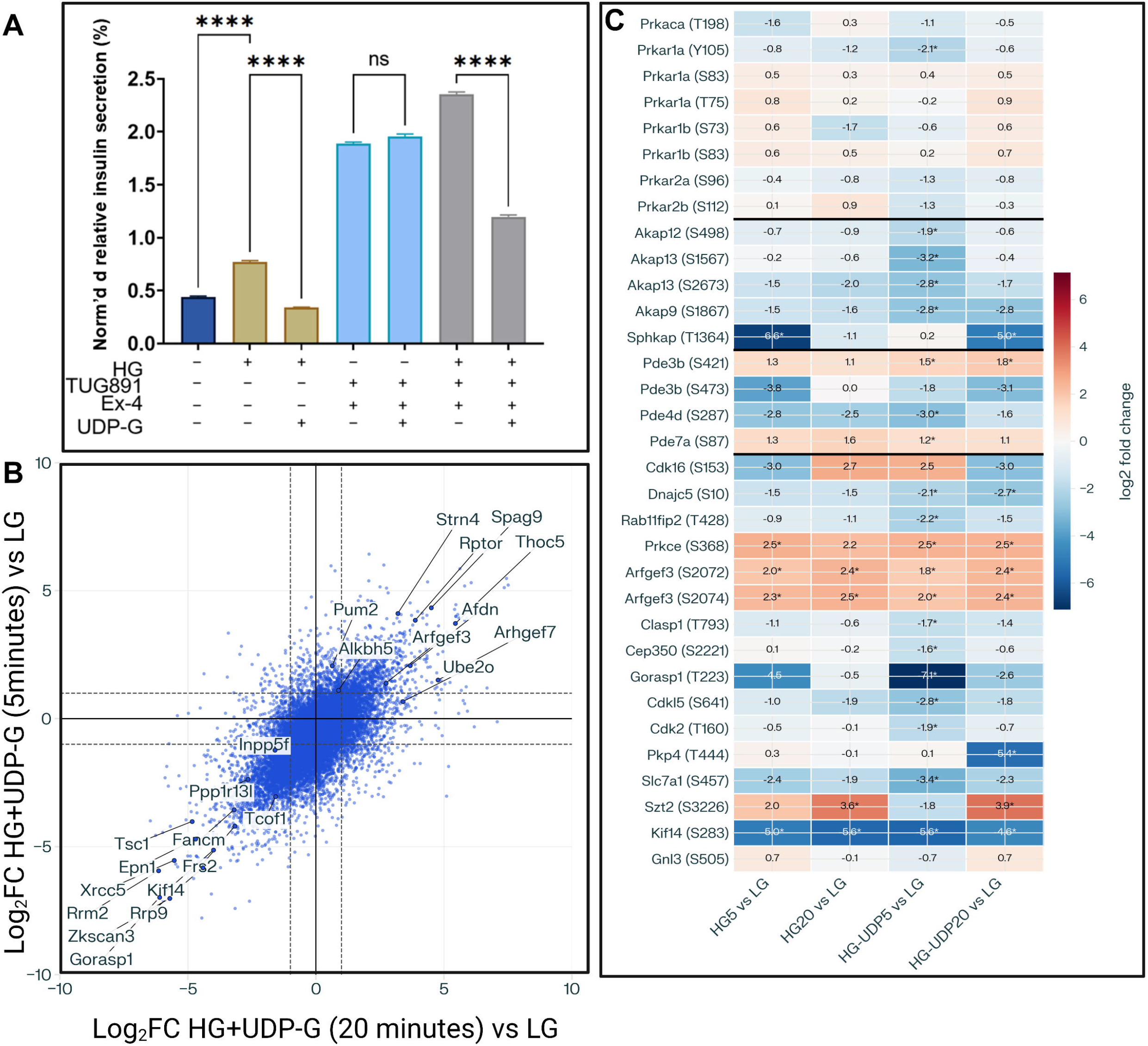
UDP-G suppresses GSIS and reshapes the phosphoproteome. (**A**) Normalized relative insulin secretion of MIN6-6 (%) under low glucose (LG: 2.8 mM), high glucose (HG: 16.7 mM), and HG with UDP-G (100 µM). Secretion was also measured with TUG891 (100 µM) + Exendin-4 (Ex4: 20 nM) ± HG, and with TUG891 + Ex4 + HG ± UDP-G (100 µM), as indicated by the +/− table below the bars. UDP-G reduced HG-stimulated secretion under both conditions. Cells were serum- and glucose-starved for 2 hr before treatment, and samples were collected at 15 min after treatment. N = 6. Error bars = SEM. Statistical significance was assessed via One-Way ANOVA, with \**P* < 0.05; \*\**P* < 0.01; \*\*\*\**P* = 0.00001. Plots were generated using GraphPad Prism software. (**B**) Scatter plot of phosphosite changes, comparing log2 fold change (log2FC) for HG + UDP-G at 20 min vs low glucose (LG; x-axis) against HG + UDP-G at 5 min vs LG (y-axis). Each dot represents one phosphosite. Dashed lines mark log2FC = ±1. Selected proteins with the largest changes are labeled, such as Strn4, Rptor, Spag9, Thoc5, Arfgef3, Arhgef7, Tsc1, Kif14, and Gorasp1. (**C**) Heat map of log2FC for selected phosphosites, including PKA subunits and known regulators in the PKA pathway: AKAPs and phosphodiesterases. Columns show HG at 5 min, HG at 20 min, HG + UDP-G at 5 min, and HG + UDP-G at 20 min, each vs LG. Red indicates increased and blue indicates decreased phosphorylation. Asterisks mark sites that pass the significance threshold (adjusted P < 0.005).

Under LG, co-stimulation with Ex4 and TUG891 elevated the secreted-to-intracellular ratio ∼4-fold relative to the LG control. Addition of UDP-G to the LG + Ex4 + TUG891 condition did not significantly alter insulin secretion (**Fig. 1A**). Under HG, Ex4 and TUG891 increased the ratio ∼2.3-fold; adding UDP-G reduced it by ∼31%, and HG + UDP-G reduced the ratio by ∼56% relative to HG alone (**Fig. 1A**). We also observed that insulin secretion in the HG + Ex4 + TUG891 + UDP-G condition fell below that of LG + Ex4 + TUG891, suggesting at least a partial inhibition of both stimulatory GPCR-induced insulin secretion and glucose-stimulated insulin secretion. These data support a model in which P2Y14 acts as a glucose-gated brake on both basal and GPCR-enhanced secretion, leading us to ask what signaling mechanisms help coordinate this process.

### UDP-G reshapes glucose-driven phosphorylations

UDP-G reduced insulin secretion only under HG, even in the presence of stimulatory agonists for FFAR4 and GLP1R. To find the signaling behind this brake, we profiled UDP-G on its own, without stimulatory agonists. Because P2Y14’s inhibitory activity relies upon the presence of glucose, we kept HG in every condition and compared HG with HG + UDP-G against an LG control.

Previous studies have shown that β-cell signaling in mouse islets changes within minutes of stimulatory GPCR activation, and that the early and later phases of the GSIS response differ.^23^ We asked whether an inhibitory GPCR such as P2Y14 follows a similar time course. To test this, we sampled three replicates each of two different time points (5 and 20 min) after glucose stimulation with and without 100 μM UDP-G for phosphoproteomic study.

Though most phosphorylation changes induced in the UDP-G condition are stable across both the 5 and 20 min time points, we do note individual sites that follow different kinetics (**Fig. 1B**). Fold changes versus LG at 5 and 20 min were correlated (r = 0.65; 18,257 phosphosites). Of the 3,599 sites that changed more than 2-fold at both time points, 92% changed in the same direction. All 67 sites that were significant at both time points also changed in the same direction.

**Fig. 1C** shows selected PKA-pathway, trafficking, and cytoskeletal sites that illustrate the main trends in the dataset. Each condition is compared with LG. The sites fell into four patterns. First, some sites rose with glucose and were not changed by UDP-G. Prkce [S368] (a key kinase that regulates membrane and cytoskeletal dynamics^24^) and Arfgef3 (a guanine nucleotide exchange factor (GEF) implicated in membrane traffic^24^) [S2072] and [S2074] increased by 1.8 to 2.5 log2 units in all four conditions, and Arfgef3 lies on the diagonal in **Fig. 1B**. Second, some sites fell only after 5 min of HG + UDP-G (HG-UDP5). Examples are Akap13 [S1567] (-3.2) (an A-kinase anchoring protein [AKAP] that binds PKA and also acts as a GEF for Rho GTPases), signaling scaffold Akap12 [S498] (−1.9), the key cell cycle regulatory kinase Cdk2 [T160] (-1.9) and centrosomal protein Cep350 [S2221] (-1.6). This was the most common pattern. Thirteen of the 33 sites in **Fig. 1C**, and 407 sites across the dataset, were significantly reduced only in the HG + UDP-G condition. Gorasp1 [T223], a Golgi protein, showed the largest drop (−7.1). It was also low at HG5 (-4.5), so this drop was not specific to UDP-G. Third, Pkp4 [T444] fell only after 20 min of HG + UDP-G (−5.4; adjusted p < 0.0001 versus HG20). Fourth, Cdk16 [S153] and Sphkap [T1364] followed opposite time courses with and without UDP-G.

Cdk16 [S153] and Sphkap [T1364] suggest that UDP-G shifts the timing of the glucose response. In HG alone, Cdk16 [S153] was low at 5 min (−3.0) and high at 20 min (+2.7). With UDP-G the order was reversed. The site was high at 5 min (+2.5) and low at 20 min (−3.0). UDP-G, therefore, raised Cdk16 [S153] phosphorylation at 5 min and lowered it at 20 min by about 5.5 log2 units each time (adjusted p = 0.025 for both). HG-UDP5 did not differ from HG20 (p = 0.83), and HG-UDP20 did not differ from HG5 (p = 0.97). Cdk16 [S153] is a known PKA site that, in other cell types, blocks cyclin Y binding. Furthermore, generation of the phosphodead [S153A] mutant has been shown to lead to increased Cdk16 activity. ^25, 26^ Cdk16 has also been linked to exocytosis and to the control of GSIS in MIN6 cells.^27^

Sphkap [T1364] followed a similar pattern but did not change sign. In HG alone, it was strongly reduced at 5 min (−6.6) and close to baseline at 20 min (−1.1). With UDP-G it was at baseline at 5 min (+0.2) and reduced at 20 min (−5.0). The UDP-G effect was significant at 5 min (adjusted p = 0.025) but not at 20 min. Sphkap is an AKAP that preferentially binds PKA-RIα/β. In mice, loss of Sphkap increases GSIS. In β-cells, active GLP1R associates with Sphkap through VAPB at ER-mitochondria contact sites, where it is proposed to support a local PKA-RIα condensate.^28^

### UDP-G alters PKA substrates and SNAP25

The identification of phosphorylations on known components of the PKA pathway (*e.g*., microtubule cytoskeleton and regulators of membrane dynamics) was consistent with our previous work showing a critical role for these pathways in glucose and agonist-stimulated insulin secretion (**Fig. 2**). Therefore, we asked how these changes in phosphosignatures translate into changes in cellular function during insulin secretion.

**Fig. 2.**
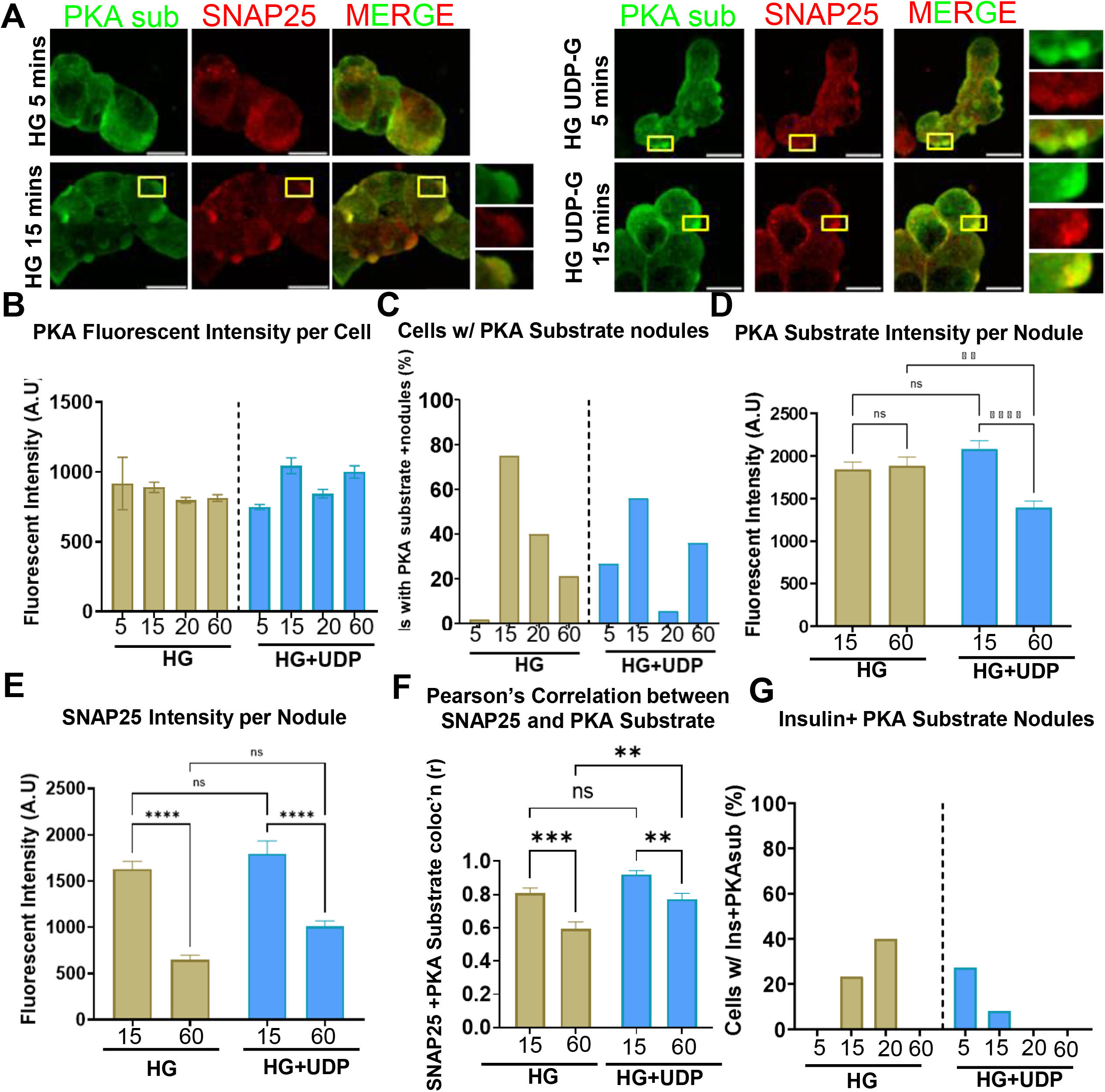
UDP-G alters the time course and composition of PKA-substrate nodules at SNAP25-positive sites. (**A**) Representative confocal images (63× magnification, z-stack 3D projection) of cells treated with high glucose (HG) or HG + UDP-G (100 µM) for 5 or 15 min, stained for phosphorylated PKA substrates (pPKA-S; green) and SNAP25 (red). Merged images are shown on the right of each row. Yellow boxes mark the nodules enlarged in the insets. Scale bars = 10 µm. (**B**) Total PKA-substrate fluorescence intensity per cell after 5, 15, 20, and 60 min of HG or HG + UDP-G. Data are presented as mean ± SEM. (**C**) Percentage of cells containing pPKA-S nodules at each time point. HG produced a peak at 15 min, with fewer cells at 20 and 60 min. HG + UDP-G produced peaks at 15 and 60 min, with a dip at 20 min. (**D**) pPKA-S fluorescence intensity per nodule at 15 and 60 min. HG + UDP-G lowered nodule intensity at 60 min compared with 15 min. (**E**) SNAP25 fluorescence intensity per nodule at 15 and 60 min. SNAP25 intensity fell between 15 and 60 min under both conditions. (**F**) Pearson’s correlation (r) between SNAP25 and pPKA-S within nodules at 15 and 60 min. The correlation fell between 15 and 60 min under both conditions. (**G)** Percentage of cells with insulin-positive pPKA-S nodules at 5, 15, 20, and 60 min. HG treatment induced insulin-positive nodules at 15 and 20 min. HG + UDP-G treatment induced them mainly at 5 min, with fewer at 15 min and none at 20 or 60 min. For **D–F**, data are presented as mean ± SEM from 50 nodules or cells across two independent experiments.

To address this question, we performed immunofluorescence at 5 min, 15 min, 20 min, and 60 min to track compartment dynamics across different experimental conditions. Because of the strong inhibitory effect of UDP-G on HG-mediated insulin secretion levels, we focused here on studying how HG compartmental dynamics during insulin secretion change over time compared to HG + UDP-G. We first used a phospho-PKA-substrate (RRXS*/T*) antibody to profile PKA-substrate candidates alongside insulin and membrane-associated proteins, comparing how each of them changes over time in response to each condition. Besides phospho-PKA substrate (hereafter referred to simply as “PKA substrate”) to track PKA activity (green), we stained for SNAP25 as a marker of SNARE exocytosis machinery (red), and insulin to track granule dynamics (white) (**Fig. 2A**). In general, we did not observe significant changes in the intensity of PKA substrates throughout the time course (**Fig. 2B**). This is consistent with the fact that we do not observe a significant change in the abundance of the activating phosphorylation for the PKA catalytic subunit (PKACA [T198], **Fig. 1C**). What we do observe, though, is a dynamic redistribution of PKA substrates throughout the time course that differs between treatment conditions. We observe that PKA substrates localize to “nodules” at the cell surface that are not apparent in LG conditions (**Fig. 2C-D**). Though these nodules were present in both HG and HG + UDP-G, these structures emerged as early as 5 min for the HG + UDP-G condition while they did not appear until 15 min for the HG condition (**Fig. 2C**). Furthermore, while HG-induced nodules seem to emerge as a single wave over the 60 min time course (peaking at ∼75% of cells with nodules at 15 min), the HG + UDP-G condition appears to show multiple waves of nodule formation, peaking at ∼56% of cells at 15 min followed by a striking drop at 20 min (as discussed further in the following section) and then a return again to ∼36% of cells at 60 min.

We observe that, in each of these conditions, SNAP25 colocalizes with these PKA-substrate nodules. The intensity and degree of colocalization, though, varied with condition and time. Under HG alone, PKA-substrate and SNAP25 intensities were comparable to those of HG + UDP-G at the same time point, along with the degree of colocalization (r = 0.81 vs r = 0.92, respectively, as measured by Pearson correlation coefficient; **Fig. 2D-F**). At 60 min, though, we observed key differences in nodule intensity and colocalization between the two conditions. First, while PKA-substrate intensity at the nodules remains constant at 60 min under HG, we observe a ∼25% decrease in PKA-substrate intensity in the HG + UDP-G condition (**Fig. 2D**). On the other hand, both HG and HG + UDP-G show the same ∼60% drop in SNAP25 intensity at nodules (**Fig. 2E**). This is further reflected in the drop in colocalization scores for both conditions at 60 min (r = 0.59 for HG and r = 0.77 for HG + UDP-G). Altogether, these data suggest a role for UDP-G in altering the dynamics of exocytosis machinery and redistribution of PKA-substrate function during GSIS.

Having established these key differences in SNAP25 and PKA-substrate distribution between HG versus HG + UDP-G conditions, we asked how this change in the exocytosis machinery altered insulin localization itself (**Fig. 2A,F**). Upon co-staining for these three markers and quantifying the number of cells with PKA-substrate/SNAP25 nodules that also contain insulin, we see differences in both localization and timing between HG vs HG + UDP-G conditions. First, we note that while insulin enters nodules in the 15 and 20 min windows for the HG condition, under HG + UDP-G insulin instead localizes in nodules earlier, with peak localization at 5 min and diminished localization with every subsequent time point (**Fig. 2F**). Furthermore, while the HG condition leads to relatively diffuse distribution of insulin throughout the time course, we observe that HG + UDP-G leads to a redistribution of insulin over time that reaches its peak at 20 min, as described further below (**Fig. 2A**).

### P2Y14 stimulation leads to dynamic rearrangement of exocytosis machinery into linear structures compared to HG stimulation alone

In comparing the 20 min time point between both HG and HG + UDP-G conditions, what was especially striking was the redistribution of SNAP25 (red)/PKA substrate (green) into linear “streaks” that only emerged in the presence of UDP-G (**Fig. 3A**). These structures appeared in ∼50-60% of cells and were absent from all other treatment conditions. Upon co-staining for insulin in HG + UDP-G (white), we observe that while early insulin localization is similar in patterning to that of the HG condition, the insulin pool becomes more compact over time. By 20 min, we observe strong localization of insulin along cell-cell junctions, along with a small subset of SNAP25/PKA-substrate streaks (either directly adjacent or overlapping) (**Fig. 3A**). Upon performing Pearson’s correlation analysis to compare the degree of colocalization between SNAP25 vs PKA substrate vs insulin, we observe that SNAP25:PKA substrate have a strong correlation coefficient (r = 0.89), whereas SNAP25 and PKA-substrate distributions correlate have weaker correlation with insulin distribution (r = 0.70 and r = 0.67, respectively) (**Fig. 3B**).

**Fig. 3.**
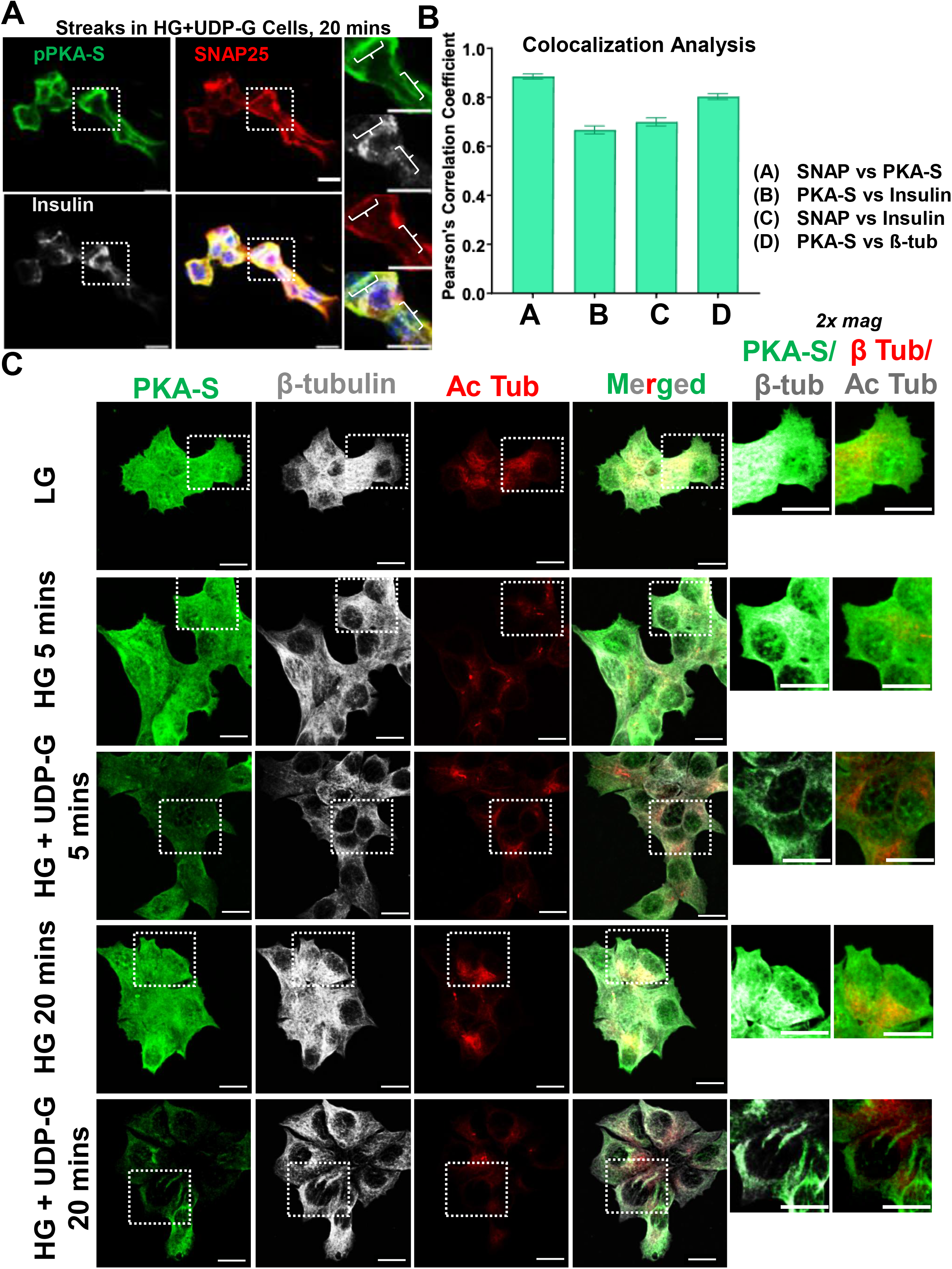
UDP-G attenuates glucose-induced PKA-substrate phosphorylation and alters its association with the microtubule network. (**A**) Images of PKA-S streaks, stained for pPKA-S (green), SNAP25 (red), and insulin (gray), with single-channel insets. Scale bars = 5 µm. (**B**) Pearson’s correlation coefficients for colocalization of SNAP25 vs pPKA-S (*A*), pPKA-S vs insulin (*B*), SNAP25 vs insulin (*C*), and pPKA-S vs β-tubulin (*D*). (**C**) Representative confocal images (63× magnification, z-stack 3D projection) of cells under low glucose (LG), high glucose (HG) for 5 or 20 min, or HG + UDP-G for 5 or 20 min, stained for phosphorylated PKA substrates (pPKA-S; green), β-tubulin (gray), and acetylated tubulin (Ac Tub; red). Dotted boxes mark the enlarged regions shown on the right. HG + UDP-G for 20 min reduced pPKA-S signal and left streak-like pPKA-S structures along the microtubules.

We next asked what the composition of these streaks was. Morphologically, the structures resembled the microtubule cytoskeleton. We therefore co-stained cells with PKA substrate (green), β-tubulin to mark the total microtubule cytoskeleton (white), and acetylated tubulin (red) to distinguish if it is specifically the acetylated pool that may be colocalizing (**Fig. 3C**). We observed strong colocalization of β-tubulin (but not acetylated tubulin) at the PKA-substrate/SNAP25 streaks, presenting with strong correlation coefficients (PKA substrate:β-tubulin r = 0.80; SNAP25:β-tubulin r = 0.89) (**Fig. 3B**). In tracking PKA substrate, β-tubulin, and acetylated tubulin localization over time in HG versus HG + UDP-G conditions, we note that while PKA-substrate distribution under HG appears fairly consistent throughout the cell throughout the time course (with the only remodeling occurring at the site of nodule formation), HG + UDP-G treatment leads to broad rearrangement of PKA-substrate pools into tighter structures (**Fig. 3C**) that eventually form the streaks. Interestingly, while PKA substrate and acetylated tubulin show no clear distribution patterning under HG treatment, induction with HG + UDP-G actually appears to lead to PKA substrates specifically being sequestered away from the acetylated tubulin pool (noting virtually no “yellow” suggestive of colocalization between the green PKA substrate and the red acetylated tubulin) (**Fig. 3C**). On the other hand, we observe tight bundles of β-tubulin alone that colocalize strongly with PKA substrate, particularly at 20 min. Taken together, these data reveal context-specific redistribution of SNAP25 and PKA substrate that suggest a role for UDP-G in suppressing key trafficking machinery required for insulin granule release.

### P2Y14 stimulation leads to differential regulation of primary cilia and the microtubule cytoskeleton

Based on our finding that specific pools of microtubules are being differentially regulated in the context of exocytosis machinery upon UDP-G treatment, we were curious to see whether other aspects of microtubule dynamics and function may be regulated by P2Y14 stimulation. Previous studies by our lab noted that the stimulatory GPCRs GLP1R and FFAR4 differentially regulate the microtubule cytoskeleton upon co-stimulation with HG.^11^ Prior work has demonstrated that microtubules depolymerize at the cell periphery upon stimulation with HG, enabling the release of insulin.^20, 21^ On the other hand, stimulation of GLP1R and FFAR4 either individually or in combination led to decreased microtubule depolymerization.^11^ Furthermore, while HG induced mass deacetylation of microtubules, GLP1R and FFAR4 stimulation led to reduced microtubule deacetylation and faster recovery of acetylated microtubules. In addition, stimulation of FFAR4 specifically led to increased ciliary elongation compared to GLP1R or HG treatment alone.^11^ We were curious to see whether P2Y14, a ciliary receptor that inhibits insulin secretion, led to any changes in β-cell regulation of the microtubule cytoskeleton.

We began by assessing the effects of P2Y14 stimulation on ciliary length (**Fig. 4A-B**). Cells were treated with either LG, HG, HG + UDP-G, HG + TUG891, or HG + TUG891 + UDP-G, and time points were collected at both 5 min and 20 min. Coverslips were stained with anti-acetylated tubulin as a classic marker of primary cilia^11, 29^ and DAPI to mark nuclei. Only HG + TUG891 stimulation led to ciliary lengthening, with cilia reaching ∼4 µm in length compared to all other conditions having primary cilia that average ∼2 µm in length (**Fig. 4A-B**). These data suggest that (a) not all ciliary receptor stimulation leads to ciliary lengthening, and (b) P2Y14 may in fact negatively regulate FFAR4 microtubule regulatory function in the primary cilium.

**Fig. 4.**
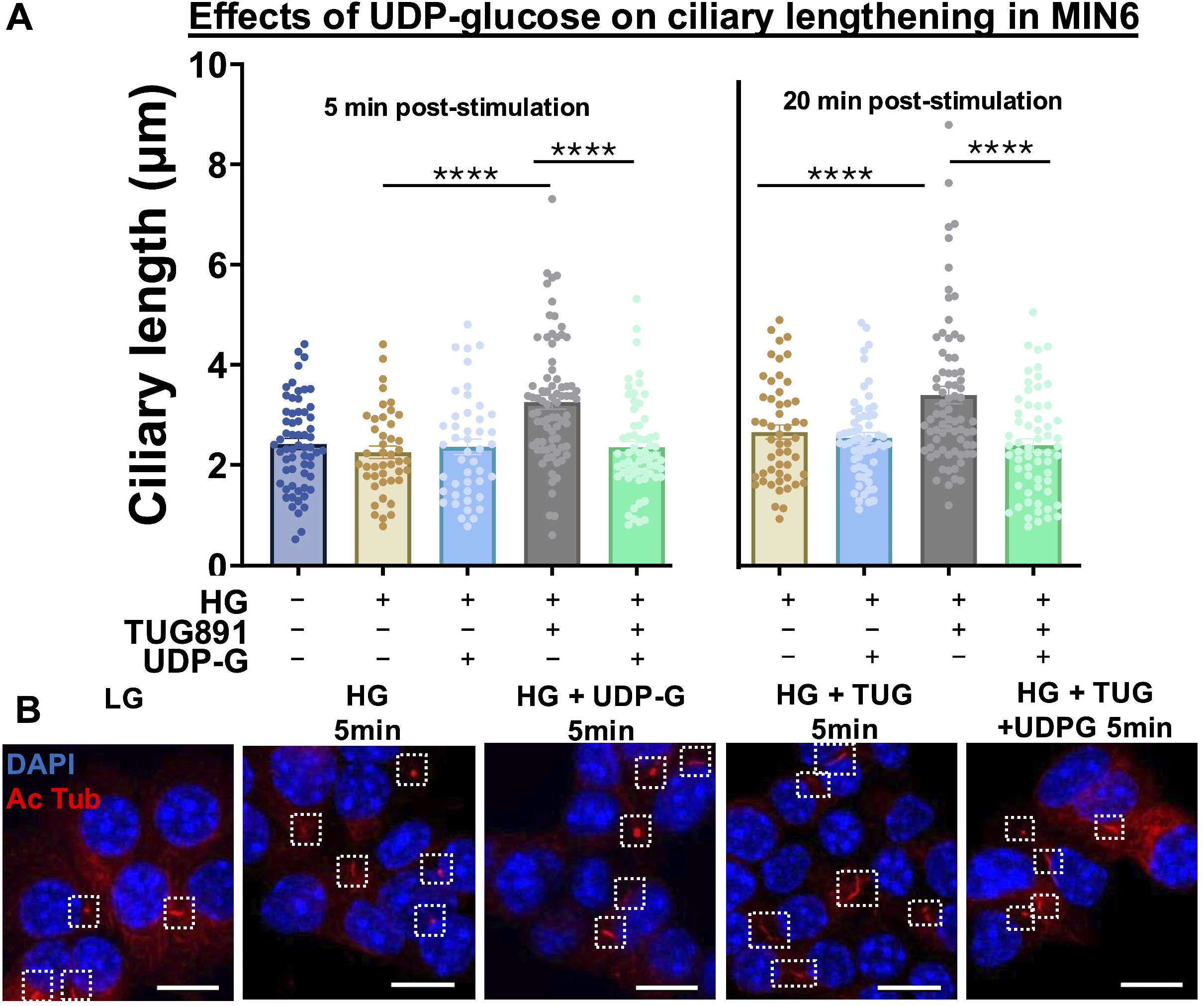
UDP-G blocks TUG891-induced ciliary lengthening in MIN6 cells. (**A**) Ciliary length (µm) in MIN6 cells at 5 and 20 min post-stimulation. Conditions were low glucose (LG, 5 min only), high glucose (HG), HG + UDP-G (100 µM), HG + TUG891, and HG + TUG891 + UDP-G, as indicated by the +/− table below the bars. Each dot is one cilium. Bars show mean ± SEM from >100 cilia across three independent experiments. TUG891 increased ciliary length relative to HG alone at both time points. Adding UDP-G prevented this increase and returned cilia to HG levels. UDP-G alone did not change ciliary length. (**B**) Representative confocal images of cells at 5 min under LG, HG, HG + UDP-G, HG + TUG891, and HG + TUG891 + UDP-G, stained for acetylated tubulin (Ac Tub; red) and nuclei (DAPI; blue). Dotted boxes mark cilia. Scale bars = 10 µm.

Having established that P2Y14 stimulation leads to differential regulation of primary cilia microtubules, we tested whether other aspects of the microtubule cytoskeleton are differentially regulated (**Fig. 5A-D**). To do so, we stained for both acetylated tubulin as well as β tubulin (to mark the total microtubule cytoskeleton). We first assessed the effects on total microtubule cytoskeleton and noted that treatment with UDP-G in the presence of HG led to reduced microtubule disassembly at both time points compared to HG (**Fig. 5C**). In fact, at the 20 min time point, HG + UDP-G had significantly *higher* percentage coverage of cell volume with β-tubulin positive microtubules compared to the LG control, suggesting potential over-compensation (∼55% vs ∼45% coverage on average) (**Fig. 5C**). Interestingly, HG + TUG891 and HG + TUG891 + UDP-G conditions appeared similar in phenotype at both time points, with all 4 conditions having maximal microtubule density at ∼55% cell coverage on average. We do note, though, that HG + TUG891 + UDP-G leads to increased β-tubulin microtubule intensity at the 20 min time point relative to all the other conditions tested, perhaps a result of differential epitope availability for antibodies to access (**Fig. 5B**). Altogether, these data suggest that both GPCRs play a protective role in ensuring preservation of the β-tubulin-positive microtubule cytoskeleton.

**Fig. 5.**
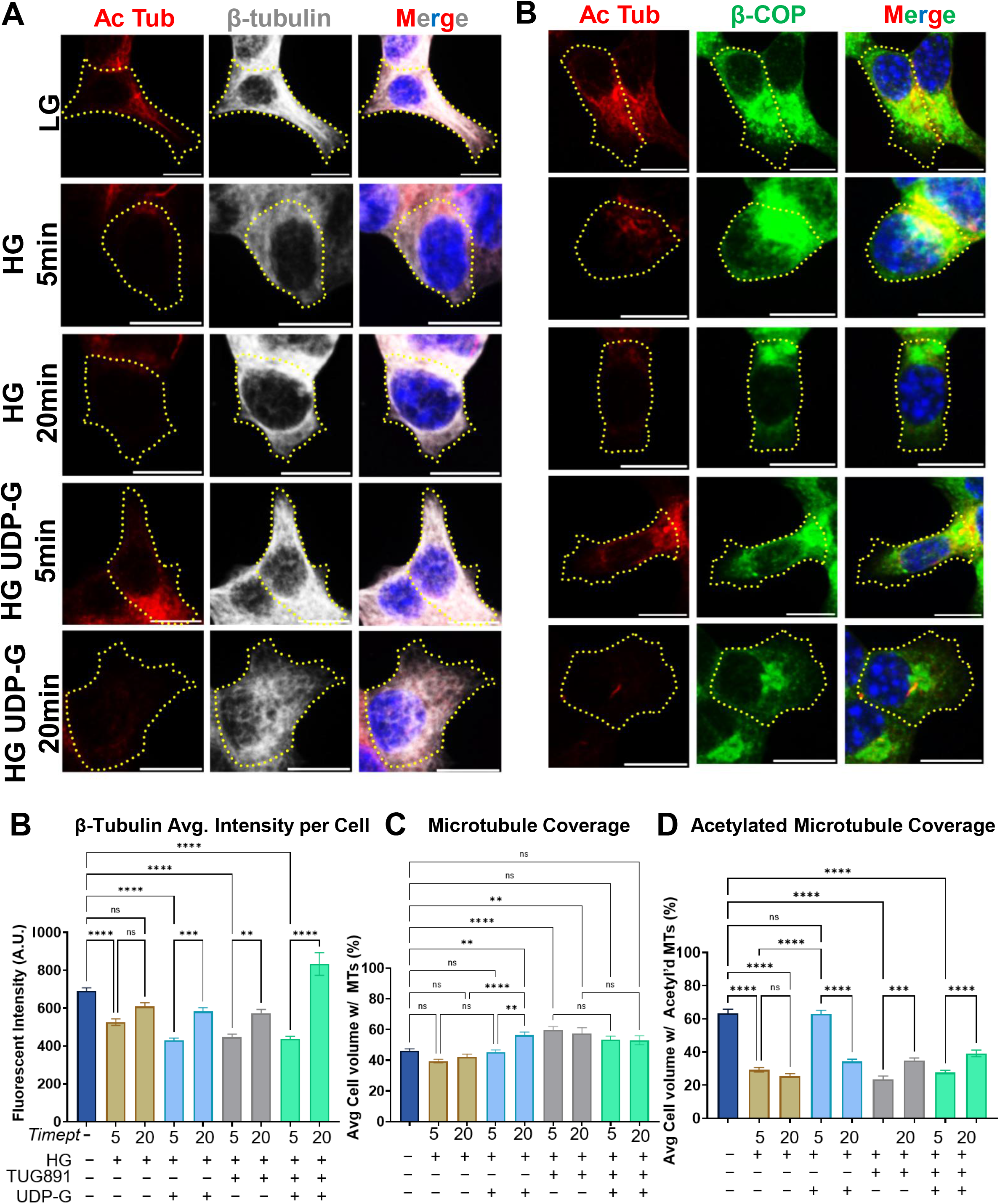
Glucose and UDP-G change microtubule acetylation and β-COP distribution in MIN6 cells. (**A**) Representative images of cells under low glucose (LG), high glucose (HG) for 5 or 20 min, or HG + UDP-G (100 µM) for 5 or 20 min, stained for acetylated tubulin (Ac Tub; red), β-tubulin (gray), and nuclei (DAPI; blue in the merge). Yellow dotted lines outline individual cells. Scale bars = 10 µm. (**B**) The same conditions stained for Ac Tub (red) and β-COP (green), with DAPI in the merge. Yellow dotted lines outline individual cells to mark cell periphery. Scale bars = 10 µm. (**C)** Average β-tubulin fluorescence intensity per cell (A.U.) after 5 or 20 min under the conditions shown in the +/− table: HG, HG + TUG891, and UDP-G, each alone and combined. **D**) Microtubule coverage, shown as the average percentage of cell volume containing microtubules. (**E**) Acetylated microtubule coverage, shown as the average percentage of cell volume containing acetylated microtubules. HG reduced acetylated microtubule coverage compared with LG. UDP-G at 5 min preserved it at about the LG level. Data in **C–E** are mean ± SEM from three independent experiments, ∼100 cells per replicate.

We then examined whether the acetylated tubulin pool showed differential regulation between our experimental conditions (**Fig. 5D**). Interestingly, HG + UDP-G leads to *delayed* microtubule deacetylation, with significant loss of acetylated microtubules not occurring until the 20 min time point (reducing from ∼60% at 5 min to ∼30% at 20 min). On the other hand, in the presence of HG + TUG891 stimulation, the pattern of microtubule deacetylation by 5 min (down to ∼30%) followed by recovery at 20 min (∼40%) is maintained with or without HG (**Fig. 5D**). Therefore, in this context it appears that P2Y14 is specifically titrating the microtubule deacetylation response in the context of HG and that stimulation of the ciliary GPCR FFAR4 with TUG891 blocks the altered dynamics observed in HG + UDP-G alone.

## DISCUSSION

Pancreatic β-cells integrate glucose with stimulatory and inhibitory GPCR inputs, but little is known about how these different pathways integrate with one another to modulate the insulin secretion response. Here, we asked how a negative regulator of insulin secretion, the UDP-G receptor P2Y14, modifies secretory responses induced by either glucose alone or by glucose plus FFAR4 and GLP1R agonists. Our findings revealed that while treatment with UDP-G lowered secretion under HG conditions (even in the presence of stimulatory agonists Ex4 and TUG891), UDP-G had no significant effect on insulin secretion levels induced under LG conditions (**Fig. 1A**). Our imaging and phosphoproteomic data suggest that this restraint involves the microtubule network and the exocytotic machinery near the cell surface. Our findings also reveal critical insight into how an inhibitory receptor can reshape specific features of the signaling landscape thereby enabling it to titrate the insulin secretion response in the presence of glucose and agonists of the stimulatory receptors FFAR4 and GLP1R.

### A glucose-gated brake

Our findings reveal that P2Y14 regulation of insulin secretion is highly glucose dependent. UDP-G is produced during glucose metabolism and is then secreted,^17, 19, 30^ so P2Y14 activation could scale with metabolic state. This would, therefore, make UDP-G a feedback signal that tempers secretion once glucose has engaged the pathway to prevent spurious insulin secretion. This interpretation is consistent with our data thus far but remains to be tested directly. Our studies are also limited by the use of an exogenous agonist at one concentration (100 µM); therefore, we have little insight into how the response is modulated *in vivo*. For example, we do not yet know what concentration of endogenous UDP-G is released upon glucose stimulation. Furthermore, future work applying P2Y14 antagonists or inducing genetic loss of function would help probe mechanism. UDP-sugars are also known to activate other targets.^30^ Therefore, though our data are consistent with P2Y14-mediated signaling, further work is needed to attribute specific phenotypes to specific UDP-sensing receptor activity. Finally, though we do detect reduced secretion under HG + Ex4 + TUG891 + UDP-G to levels below those of LG + Ex4 + TUG891, we do not know which pathways the brake acts on, or to what degree. Our data suggest that the brake acts on both glucose-dependent and agonist-enhanced secretion, though further work is required to tease apart the degree to which P2Y14 crosstalk modulates different insulin secretion regulatory pathways (*e.g*., how P2Y14 signaling modulates GLP1R- versus FFAR4-induced insulin secretion).

### Timing of signaling, not only magnitude

Our phosphoproteomic data suggest that UDP-G more likely alters the timing of glucose-induced signaling rather than operating through discrete, receptor-specific mechanisms. Most UDP-G-induced changes were consistent across the 5 and 20 min time points, and the direction of change corresponded at both time points for nearly all sites that changed more than two-fold at both (**Fig. 1B**). Notable exceptions included sites whose order of change reversed over time, including phosphorylations of Cdk16 [S153] and Sphkap [T1364] as key examples. Cdk16 [S153] is a PKA site that, in other cells, blocks cyclin Y binding and so restrains Cdk16 activity.^25, 26^ Sphkap is an AKAP that preferentially binds PKA-RIα and, in β-cells, forms a PKA-RIα condensate with GLP1R.^28^ Shifts in these sites could mean that P2Y14 signaling helps to modulate when, and possibly where, PKA acts. This is consistent with the Gi/o-mediated fall in cAMP that P2Y14 is expected to cause.^31^ It is also consistent with the unchanged activating phosphorylation of the PKA catalytic subunit that we observed in our dataset. This model remains to be tested. Future studies will require measurement of cAMP, PKA activity, or the function of these sites to test the model that it is the compartmentalization of PKA activity rather than differential activation of the pathway that facilitates P2Y14 inhibitory activity. Given the sample size and the number of sites, individual site-level interpretations should be treated as candidates for mechanistic follow-up.

### PKA-substrate and SNAP25 structures at the cell surface

We found that treatment of MIN6 cells with HG induced the formation of nodules at the cell surface that contain phospho-PKA substrates and SNAP25; stimulation with UDP-G pro-rated the formation and disappearance of these nodules during our 1 hr time course. At 20 min, UDP-G also produced linear streaks along β-tubulin-positive microtubules, with insulin granules sitting adjacent to rather than colocalizing with the streaks (**Fig. 3**). One possible interpretation is that, at later time points, P2Y14 signaling diverts exocytotic components onto microtubules so that they traffic away from the sites where granules would normally fuse and release. Such a model is consistent with our data demonstrating reduced insulin secretion (**Fig. 1**) and reduced incorporation of insulin into nodules at later time points upon treatment with HG + UDP-G (**Fig. 3**). There are some caveats to this model, though. Our PKA-substrate antibody recognizes the RRX(pS/pT) motif, which other basophilic kinases can also phosphorylate.^32, 33^ Our imaging, therefore, reports the presence/absence of phospho-PKA-motif substrates, not PKA activity itself.

Colocalization coefficients also depend on the region analyzed and cannot show that a protein is bound to, or transported along, a microtubule. Higher-resolution imaging, live-cell tracking of granules, or biochemical association assays would be needed to distinguish between these possibilities.

### Microtubule stability, acetylation, and secretion

Glucose destabilizes the peripheral microtubule network and promotes deacetylation, which is predicted to facilitate the uncaging of insulin granules and later exocytosis into the extracellular space (**Figs. 4–5**).^11, 20, 21^ Previously, we found that FFAR4 and GLP1R agonists attenuate this microtubule deacetylation response, as well as peripheral microtubule disassembly.^11^ Our studies reveal that stimulation with UDP-G also reduced microtubule disassembly and delayed microtubule deacetylation, even though it suppresses secretion. This adds complexity to the question of what role microtubule acetylation plays in modulating insulin secretion. These data along with our previous research suggest that both stimulatory and inhibitory receptors can preserve acetylated microtubules while producing opposite functional outcomes. A possible reconciliation is that location and timing matter more than overall acetylation. Stimulatory inputs may preserve acetylated microtubules that support granule delivery, whereas P2Y14 signaling may stabilize microtubules in a way that retains a peripheral barrier, consistent with the nodule and streak phenotypes. It is also important to note that while P2Y14 stimulation initially preserved the acetylated microtubule network, at later time points we observe that the acetylated microtubule network decreases (**Fig. 5B-D**). Simultaneously, we observe that total microtubule network coverage increases with time (**Fig. 5B-D**). One possible explanation is that the decrease in acetylation at later time points is in fact due to an increase in the proportion of newly formed microtubules that have not yet been acetylated. We cannot distinguish this from other explanations with the present data. Testing it would require measuring acetylation and granule position at the cell periphery directly, and perturbing ATAT1 or HDAC6 activity.^34–37^

### Opposing receptors acting on a shared structure

Both FFAR4 and P2Y14 are reported to signal from the primary cilium, and UDP-G returned TUG891-induced ciliary elongation to the HG baseline without altering ciliary length on its own. This suggests P2Y14 restrains the FFAR4 response, but several mechanisms could explain it. These include competition for shared G proteins or ciliary cAMP pools, or cross-regulation at the level of a common effector. Because the other stimulatory agonist, Ex4, acts through a receptor that is not consistently ciliary, the cilium cannot be the only site of interaction.

### Limitations

Several limitations frame these conclusions. First, all experiments were performed in mouse MIN6 and MIN6-6 cell lines, which only partly reproduce the signaling environment of primary β-cells; furthermore, human islets may respond differently because of the added context of intercellular communication.^38–41^ Second, this study relies on a single agonist condition at one concentration and lacks antagonist or genetic validation of P2Y14 dependence. Third, the phosphoproteomic comparison of HG with HG + UDP-G was performed without stimulatory agonists, so we have not mapped phosphorylation in the full HG + Ex4 + TUG891 + UDP-G condition in which secretion was most reduced. Finally, many of the cell-biological readouts are correlative. We have not shown that nodules, streaks, or altered acetylation are required for the secretory effect. Despite these limitations, the work provides a baseline for how an inhibitory GPCR reshapes glucose-stimulated signaling and microtubule organization in β-cells. It also identifies phosphorylation sites and structures to test in primary cells and with receptor-specific tools. Altogether, these studies provide a strong foundation for much-needed research into negative regulators of insulin secretion and point to P2Y14 as a potential target for therapeutic intervention.

## ACKNOWLEDGEMENTS

RET was supported by Stanford Dean’s Fellowship, NIH F32 1F32GM142180-01A1, and 1 K99 GM154060-01. MOA was supported by the Stanford TRAM pilot grant. PKJ was supported by NIH grants 5R01GM114276, 2TR01GM121565, and 5UL1TR00108502. This work was made possible by the Stanford Cell Sciences Imaging Facility. Special thanks to Seung Kim and Yan Hang at Stanford University for providing us with the MIN6 cells, as well as to Wenbiao Chen from Vanderbilt University who provided us with the MIN6-6 cells for the insulin secretion assays.^22^ We would like to extend special thanks to Israel Larios and Roy Ng for providing instrumental technical support throughout the detailed experimental procedures.

## AUTHOR CONTRIBUTIONS

Conceptualization- MOA, RET, LAX; Methodology- MOA, LAX, RET; Software- MOA, RET, LAX; Investigation- LAX, MOA; Resources- RET, PKJ, MOA; Writing- RET, MOA, LAX, PKJ; Supervision- RET, MOA, PKJ; Funding Acquisition- RET, PKJ, MOA

## MATERIALS AND METHODS

### Antibodies and Reagents

The following primary antibodies were used in this study. For immunofluorescence: acetylated tubulin (clone 6-11B-1; mouse IgG2b; Santa Cruz Biotechnology; Cat #: sc-23950; 1:2000), β-tubulin (clone TUB2.1; mouse IgG1; Sigma-Aldrich; Cat #: T5201; 1:1000), phospho-PKA substrate RRX(pS/pT) (clone 100G7E; rabbit; Cell Signaling Technology; Cat #: 9624S; 1:500), insulin (clone L6B10; mouse IgG2a; Cell Signaling Technology; Cat #: 8138S; 1:1000), SNAP25 (clone 3E4B7; mouse IgG2b; Proteintech; Cat #: 60159; 1:1000) and β-COP (rabbit; gift from Richard Kahn;^42^ 1:1000 dilution from stock). All primary antibodies were diluted in 1% BSA/PBS (blocking buffer).

The following Alexa Fluor secondary antibodies (Invitrogen) were used in this study, each diluted 1:500 in blocking buffer: (i) Goat-anti-mouse IgG2b 568 (Cat #: A-21144), (ii) Goat-anti-mouse IgG1 647 (Cat #: A-21240), (iii) Donkey-anti-rabbit 488 (Cat #: A-32790), (iv) Goat-anti-mouse IgG2a 647 (Cat #: A-21241).

The following drugs were used in this study: UDP-glucose (P2Y14 agonist) (MCE; Cat #: HY-113044R), Exendin-4 (GLP1R agonist) (MCE; Cat #: HY-11096), and TUG891 (FFAR4 agonist) (MCE; Cat #: HY-100881). Sterile DI water or DMSO (Sigma-Aldrich; Cat #: 276855) was used for diluting drugs, and vehicle-matched DMSO served as the unstimulated control.

The following reagents were used for cell culture and immunofluorescence: 25 mM D-glucose DMEM (Thermo Fisher), 1 g/L D-glucose DMEM (Gibco), glucose-free DMEM (Gibco), heat-inactivated fetal bovine serum (Gemini; Cat #: 100-106), HEPES (Gibco; Cat #: 15630080), β-mercaptoethanol (Invitrogen; Cat #: 21985023), sodium bicarbonate (Gibco; Cat #: 25080-094), Penicillin-Streptomycin (Gibco; Cat #: 10378016), D-glucose monohydrate (Thermo Fisher), glass coverslips (12 mm diameter; Fisher Scientific; Cat #: 12-545-81), cell strainers (70 µm; Fisher Scientific), 16% paraformaldehyde (Electron Microscopy Sciences), Triton X-100 (Fisher Scientific), bovine serum albumin (Sigma-Aldrich), 4′,6-diamidino-2-phenylindole (DAPI; Biotium), VistaVision Histobond microscope slides (75 mm by 25 mm by 1 mm), SlowFade Gold Antifade reagent (Invitrogen), RIPA buffer, Nano-Glo® Luciferase Assay System (Promega), and white 96-well assay plates.

The following reagents were used for phosphoproteomics: Halt™ Protease Inhibitor 100× (Thermo Fisher Scientific; Cat #: 78429), Halt™ Phosphatase Inhibitor 100× (Thermo Fisher Scientific; Cat #: 78420), sodium dodecyl sulfate (SDS), triethylammonium bicarbonate (TEAB), magnesium chloride (MgCl₂), Benzonase® Nuclease (Millipore Sigma), Pierce™ BCA Protein Assay Kit (Thermo Fisher Scientific; Cat #: 23225), Pierce™ Premium Grade TCEP-HCl (Thermo Fisher Scientific; Cat #: PG82080), 2-chloroacetamide (CAA) (Sigma-Aldrich; Cat #: C0267-100G), potassium hydroxide (KOH), trifluoroacetic acid (TFA) (Fisher Scientific; Cat #: AAL06374AC), methanol (Millipore Sigma; Cat #: 900688-1L), S-Trap™ Micro Spin Columns (ProtiFi), Trypsin/Lys-C Mix Mass Spec Grade (Promega; Cat #: V5073), acetonitrile (ACN) (Honeywell; Cat #: 14261-1L), formic acid, 99.5%, Optima™ LC/MS Grade (Thermo Fisher Scientific; Cat #: A117-50), acetic acid, Empore™ C18 47 mm Extraction Disk, Model 2215 (Empore; Cat #: 320907D), low-protein-binding microcentrifuge tubes, water, Optima™ LC/MS Grade (Fisher Chemical; Cat #: W6-4), ESI-L Low Concentration Tuning Mix (Agilent; Cat #: G1969-85000), PepSep C18 column (10 cm by 150 µm ID, 1.5 µm beads; Bruker), and 10 µm emitter (Bruker).

### Cell Culture and Media

MIN6 cells (gift from Seung Kim’s lab, Stanford University) and MIN6-6 cells (gift from Wenbiao Chen’s lab, Vanderbilt University) are murine pancreatic β-cell lines widely used to study GSIS.^22^ All media were supplemented with 10 mM HEPES, 0.1% (v/v) β-mercaptoethanol, and 1% penicillin-streptomycin. Cells were maintained in DMEM containing 25 mM D-glucose and 10% heat-inactivated FBS and were passaged at 70% confluence.

For imaging and mass spectrometry experiments, 5 × 10⁶ cells were plated per 10-cm dish. For insulin secretion assays, 1 × 10⁵ cells were plated per well of a 96-well plate. Before imaging or phosphoproteomics experiments, cells were serum-starved for 48 hr in DMEM containing 5 mM glucose. The medium was then replaced with low-glucose (LG; 2.8 mM) DMEM, and cells were incubated for 2 hr. After this incubation, the medium was replaced with a fresh 37°C LG medium to remove secreted factors that could confound the assay, and cells were incubated for another 15 min. Cells were then stimulated with high-glucose DMEM (30.6 mM glucose, 37 °C) mixed 1:1 with agonist at twice the final concentration, giving a final glucose concentration of 16.7 mM and the desired final agonist concentrations.

### Nano-Glo Luciferase Assay for Insulin Secretion Quantification

MIN6-6 is an engineered MIN6 β-cell subclone that expresses a modified preproinsulin construct with NanoLuc luciferase inserted into the C-peptide region.^22^ Because NanoLuc is co-secreted with insulin in equimolar amounts, insulin secretion can be quantified by luminescence. After 15 min of stimulation under the indicated conditions, the medium was collected from each well of the 96-well plate. The cells in each well were then lysed by adding 30 µL of RIPA buffer. Plates were frozen at -80 °C for 15 min to facilitate lysis and thawed at room temperature. Luciferase activity in the collected medium and in the cell lysates was measured with the Nano-Glo® Luciferase Assay (Promega) according to the manufacturer’s instructions. After the reagent was added, plates were incubated at room temperature for 15 min before reading. Luminescence was recorded on a GloMax® Explorer instrument (Promega) with a 1-min integration time. Relative insulin secretion was calculated for each well as the luminescence in the medium divided by the total luminescence (lysate), multiplied by 100, and reported as a percentage of total insulin content.

### Immunofluorescence Microscopy

Glass coverslips were placed in 35-mm tissue culture dishes, immersed in ethanol, and exposed to ultraviolet light for 10 min in a sterile hood. They were then washed four times with 1× PBS. MIN6 cells were passed through a 70-µm cell strainer to reduce clumping and plated onto the coverslip-containing dishes at 50% confluency. Cells were allowed to adhere, were serum-starved for 48 hr, were treated with low-glucose medium (2 hr), and were then exposed to the experimental conditions. After the experiment, cells were fixed with 4% PFA in 1× PBS for 15 min at 37°C.

Fixed cells were washed four times with 1× PBS and permeabilized with 0.1% Triton X-100 for 10 min. Samples were blocked in 1% BSA in 1× PBS for 1 hr at room temperature and incubated with primary antibodies diluted in blocking buffer overnight at 4 °C. Samples were washed four times with 1× PBS and incubated with secondary antibodies (1:500 in blocking buffer) for 1hr at room temperature in the dark. Coverslips were washed twice with PBS and incubated with DAPI diluted in 1× PBS for 5 min at room temperature in the dark. After three 1× PBS washes, coverslips were mounted onto slides using SlowFade Gold Antifade reagent.

### Image Acquisition and Analysis

Immunofluorescence images were acquired on a spinning disk confocal microscope (Zeiss Axio Observer Z1, Zeiss; Laser Stack, 3i; CSU-22 confocal scanner unit, Yokogawa) using a Zeiss Plan-Apochromat 63× (NA=1.4) oil objective on a vibration-dampened table with a Prime 95B scientific CMOS (sCMOS) camera (Teledyne Photometrics) and with Slidebook 2025 software. Z-stacks were collected at 0.37 μm intervals spanning the entire cell height. Images were processed and analyzed using FIJI (ImageJ version 2.14.0).

Ciliary length was assessed via manual measurements using the FIJI measuring tool. For intensity, regions of interest (ROIs) were hand drawn and measured as mean intensity. For colocalization analysis, ROIs were hand drawn and different channels were compared using “Coloc 2”. When Z-stacks were used, they were maximum-intensity projected and contrast was reset. Background subtraction was performed using a rolling ball radius of 30 pixels with the “sliding paraboloid” option. Further brightness/contrast conditions were adjusted in Microsoft Office Powerpoint, using the same adjustments across all experimental conditions.

### Statistical Analysis

Data analysis and plotting were performed using Microsoft Excel and Python (Jupyter Notebooks). Significance thresholds were *P < 0.05; **P < 0.01; ***P < 0.001; ****P < 0.0001. Phosphoproteomic experiments were performed in n = 3 biological replicates. Plots were generated via GraphPad Prism software. For immunofluorescence experiments, a minimum of 5 images per condition were acquired per biological replicate, with 50-100 cells each. All image quantification was performed via FIJI imaging software.

### Mass Spectrometry and Phosphoproteomics

#### Phosphoproteomics of MIN6: Sample Preparation

Cells were lysed in 500 µL of lysis buffer (5% SDS, 50 mM TEAB, 2 mM MgCl₂, 2× Halt protease inhibitor, 2× Halt phosphatase inhibitor, pH 8.5) and scraped from the plate. Samples were snap-frozen until processing. Lysates were treated with 750 units of Benzonase (3 µL of 250 U/µL; Millipore-Sigma) for about 15 min at room temperature to degrade nucleic acids. They were then sonicated on ice (3 × 5 s). Protein concentration was determined by BCA assay. Proteins (500 µg) were reduced with 10 mM TCEP and alkylated with 10 mM chloroacetamide (prepared fresh) for 30 min at room temperature in the dark. Excess alkylating agent was quenched with 15 mM DTT for 15 min at room temperature in the dark. Samples were acidified with TFA (∼35 µL, to pH < 1), and 3.4 mL of ice-cold S-Trap binding/wash buffer (90% methanol, 100 mM TEAB) was added. The mixture was loaded onto an S-Trap column (ProtiFi) and centrifuged at 4,000 rpm for 30 s. The column was washed four times with 3 mL of binding/wash buffer (4,000 rpm, 30 s) and transferred to a clean 15 mL collection tube. Proteins were digested on-column with Trypsin/Lys-C at a 1:50 enzyme-to-protein ratio in 350 µL of 50 mM TEAB and digestion proceeded overnight at room temperature. Peptides were eluted sequentially with 500 µL of 50 mM TEAB, 500 µL of 50% acetonitrile/0.1% formic acid, and 500 µL of 0.1% formic acid (4,000 rpm, 1 min each). The eluates were pooled and dried in a SpeedVac.

#### Peptide cleanup and phosphopeptide enrichment

Peptides were acidified with TFA, centrifuged, and desalted on Sep-Pak tC18 1 cc cartridges. Peptide concentration was measured with the Pierce Quantitative Peptide Assay (Thermo Fisher) to ensure equal input for enrichment. Phosphopeptides were enriched with the High-Select Fe-NTA IMAC kit (Thermo Fisher) according to the manufacturer’s instructions. Enriched phosphopeptides were desalted on homemade StageTips with two C18 Empore disks. The tips were conditioned with methanol (2 × 100 µL), 80% acetonitrile/0.1% acetic acid (1 × 100 µL), and 1% acetic acid (2 × 100 µL). Phosphopeptides were loaded in 100 µL of 1% acetic acid, washed three times with 100 µL of 1% acetic acid, and eluted twice with 30 µL of 80% acetonitrile/0.1% acetic acid.

#### Liquid chromatography

Peptides were separated on a nanoElute nanoflow system coupled online to a timsTOF HT mass spectrometer (Bruker) through a CaptiveSpray nanoelectrospray source. Separation used a PepSep reversed-phase column (10 cm × 150 µm ID, 1.5 µm C18 beads; Bruker) with a 10 µm emitter, held at 50 °C. Mobile phase A was 0.1% acetic acid in water, and mobile phase B was 0.1% acetic acid in acetonitrile. Peptides were eluted at 400 nL/min with a linear gradient of 2–33% B over 60 min, followed by a wash at 95% B and re-equilibration.

#### MS acquisition

Data were acquired on the timsTOF HT in DDA-PASEF mode. The TIMS elution voltage was calibrated linearly to reduced ion mobility (1/K₀) using three Agilent ESI-L Tuning Mix ions (m/z 622, 922, and 1222). The scan ranges were m/z 100–1700 and 1/K₀ 0.7–1.3 V·s/cm². Ramp and accumulation times were both 100 ms. PASEF precursors were selected from TIMS-MS survey scans with the PASEF scheduling algorithm. A polygon filter in the m/z–ion mobility plane prioritized likely peptide precursors over singly charged background ions. Quadrupole isolation width was 2 Th for m/z < 700 and 3 Th for m/z > 700. Collision energy increased linearly from 20 to 60 eV across the 1/K₀ range.

#### Data analysis

Raw files were searched with MSFragger against the NCBI mouse RefSeq protein database. The precursor mass tolerance was 10 ppm, and the fragment tolerance was 20 ppm. Searches included variable S/T/Y phosphorylation and up to three variable modifications per peptide in addition to standard modifications. Results were filtered at 1% FDR with Percolator and ProteinProphet. Label-free quantification used IonQuant with run-to-run normalization and match-between-runs (retention time tolerance 0.4 min, ion mobility tolerance 0.05 1/K₀).

